# The best-looking place is not always the right choice: male insemination strategies of the squid *Ommastrephes bartramii* in relation to seminal receptacle availability

**DOI:** 10.64898/2026.12.21.775814

**Authors:** Yoshihiro Matsuyama, Shun Kamei, Kentaro Oguro, Noriyosi Sato, Yoshiki Kato, Akihiko Mougi, Noritaka Hirohashi

## Abstract

Sperm allocation theory predicts that males modulate the quality or quantity of their ejaculate in response to the female’s reproductive status to maximize reproductive success. In certain squid species, males adjust insemination sites within a female based on her mating history and fecundity, a process called within-female sperm allocation. Because fertilization rates depend on sperm storage location, males should allocate sperm to the site with the highest chance of success. Hence, the reasons for male insemination in multiple sites remain unclear. To address this question, we investigated whether the pelagic squid *Ommastrephes bartramii* conditionally allocates sperm to different locations on the female buccal membrane (BM), the exclusive transfer site for spermatangia (SPs). The BM contains numerous seminal receptacles (SRs) that are widely distributed but more densely concentrated in the ventral half of the BM. We found that both individual variability and bilateral symmetry are remarkably high in the SR distribution patterns, indicating that individual SR positions are developmentally determined. The SP patterns, initially skewed ventrally, become more closely matched to the SR patterns as the number of SPs increases. A mathematical model that accounts for the positional advantages of ventral transfer for sperm storage and fertilization indicates that initial insemination biases the ventral side, and as the number of SPs increases, subsequent insemination aligns with the dorsoventral SR distributions. These empirical and mathematical observations suggest that males adjust insemination sites in response to current SR availability.

## 1 Introduction

Females ordinarily evaluate and choose males to mate with, whereas males also often evaluate females to decide how much ejaculate to invest, a process known as sperm allocation [1, 2]. Males assess female quality [3–7], fecundity [8, 9], and promiscuity [10, 11] by perceiving visual [12–14], vocal [15, 16], and chemical [17] cues in a wide range of animal taxa including insects [18–22], fishes [23–25], birds [5, 26–28] and mammals [29, 30]. Thus, sperm allocation is a male mating strategy that favors optimizing lifetime reproductive success in both polyandrous and polygynous mating systems. In squids, unlike in other organisms, sperm allocation involves behavioral plasticity concerning the site of ejaculate deposition within the female. For example, in *Loliolus sumatrensis*, females have three separate locations on their bodies to receive spermatangia (SPs): the buccal membrane (BM), the basal left IV-arm, and the lateral head [31]. Individual males can use one or more of these locations to transfer SPs [31]. Initially, males prefer to choose the BM, followed by the IV-arm and then the lateral head. Changes in sperm insemination sites, as well as the simultaneous use of multiple sites by the same males, correlate with the female’s mating history and fecundity [31]. In another case, females of *Enoploteuthis chunii* have two insemination sites: one on the dorsal trunk near the posterior neck underneath the mantle, and another inside the lateral pouch on the right trunk within the mantle cavity [32]. The dorsal site serves as the primary sperm reservoir and is used exclusively for SP transfer, whereas the lateral site functions as a secondary reservoir, utilized only when the primary site contains more than approximately one hundred SPs [33]. The use of the secondary reservoir is also linked to a male-biased sex ratio that increases as the reproductive season nears its end [32]. In both species, males may choose insemination sites primarily based on the female’s mating history, presumably inferred from preexisting SPs within the female. It is also worth noting that, while males are generally considered to play a central role in choosing SP transfer sites according to the concept of sperm allocation, the significance of the potential female role in this process has yet to be clarified [34–38].

In essence, males may prefer or prioritize insemination sites based on the probability of successful fertilization [31, 32]. Furthermore, because the risk of sperm competition for storage at each insemination site changes dynamically with the presence of sperm from previous mates, males’ preference for insemination sites may also fluctuate in response to these risk changes. Therefore, we assumed that males can adjust their use of each insemination site based on the female’s mating history. Consequently, sperm allocation may occur within the female.

To test this hypothesis, we selected the neon flying squid, *Ommastrephes bartramii*, an oceanic species distributed globally from subtropical to subarctic waters in the Atlantic, Indian, and Pacific Oceans [39]. In the family Ommastrephidae, females possess numerous SRs and SPs that are widely distributed throughout the BM [39]. This contrasts with other cephalopods that have BM-located SPs, where these structures are confined to the ventral side [40, 41]. We assumed that context-dependent strategic sperm allocation may occur in *O. bartramii*, as sperm inseminated in different regions within the same BM may have unequal opportunities for fertilization success.

## 2 Materials and Methods

### (a) Specimens

We obtained dead, frozen specimens of *O. bartramii* from commercial fishing by the Itoman Fishery in Okinawa, Japan, during December 2021-February 2022, April-May 2023, and February-March 2026. Fishing occurred within the area bounded by 22°N-25°N and 125°E-132°E. We transported whole-body (15 males and 51 females) and head-only (41 females) frozen specimens to the laboratory and measured somatic and gonad indices as described in a previous report [42] (Supplementary material, table S1). Females were either maturing (stage III) or mature (stage IV) [43], with a mean gonadosomatic index (GSI) of 16.7 ± 5.7 (n = 38, Supplementary material, table S1). Female BMs that were damaged or not properly dissected were excluded from the analysis. We dissected each female BM, attached it to an angle scale plate (15 × 15 cm, polystyrene), and photographed it. The numbers of SPs and SRs on the BM were scored from the photographs as detailed below.

### (b) 2D mapping and proximity analysis

Because BM size varies among females, we standardized all BMs to make them comparable. To do so, we photographed each isolated BM after aligning it in a uniform configuration on a polystyrene plate (fig. 1A). Using ImageJ, we mapped the location of each SP and SR to 2-dimensional coordinates (1,500 x 1,500 pixels) on the size-normalized BM. In the 2-dimensional coordinate system, we set the origin at the apical tip of the beak and aligned the dorsoventral (y)-axis with the BM’s dorsal vertex. Each BM was segmented into seven compartments by drawing lines from the origin to each vertex of the heptagonal BM. Dorsal and ventral BM regions were defined by the x-axis (y=0) (Supplementary material, table S2). We marked the exact positions of SP and SR at the SP attachment site on the BM and at the SR centroid, respectively. To test whether SRs occur at locations common across individuals, we integrated BM maps obtained from 21 females and performed a proximity analysis. To analyze SP and SR densities, we counted the number of SPs and SRs in each grid cell (50 x 50 pixels).

**fig. 1.**
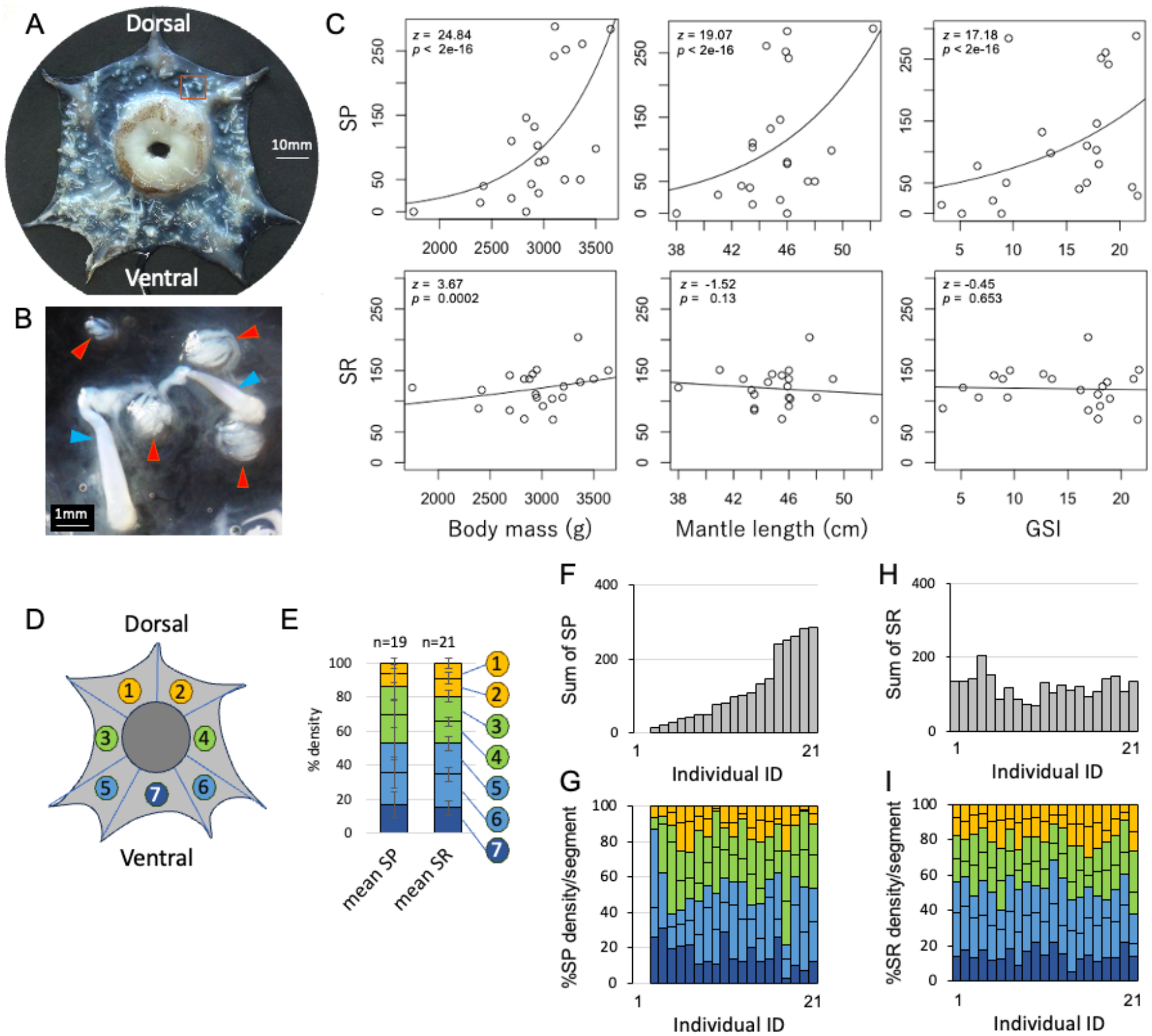
**The number of spermatangia (SPs) and seminal receptacles (SRs) on the buccal membrane (BM) in relation to growth and maturity indices of females in *Ommastrephes bartramii*** A, a representative photograph showing the entire view of the dissected BM. B, *inset*: close-up of spermatangia (SPs; *blue arrowheads*) and seminal receptacles (SRs; *red arrowheads*) embedded **i**n the BM. D: dorsal; V: ventral. **C,** the number of SP positively correlates with growth and maturity indices. Scatter plots show correlations between individual female indices for growth (body mass and mantle length) or maturity (GSI) and the number of SP (*top* panels) or SR (*bottom* panels). **D-I,** the proportions of SP and SR densities in the segmented BM areas in female individuals. **D,** block numbering of the BM areas segmented radially from the center of the beak. **E,** the proportion of the mean regional densities of SP and SR in block numbering areas. **F-I,** total numbers of SP (C) and SR (E) in individual females and the corresponding proportions of SP (D) and SR (F) densities.

### (c) Modeling

#### 1) Evolutionarily stable strategy for within-female sperm allocation

We consider an evolutionary game in which males allocate SPs between two regions of the female SR, the ventral (V) and dorsal (D) regions. The female has different numbers of SRs in the ventral and dorsal regions. We denote their numbers by MV and MD, respectively. Assuming that individual SRs have comparable storage capacities, we define KV and KD as the effective storage capacities of the ventral and dorsal regions, respectively, expressed in terms of sperm number. These capacities are proportional to the numbers of SRs in each region: KV:KD = MV:MD.

Let p be the fraction of SPs allocated to the ventral region by the resident population. If the resident population contains N SPs in total, the numbers of SPs in the two regions are NV = pN and ND = (1 − p)N.

Here, an individual male carries n SPs. A rare mutant male uses allocation strategy pm, so that its numbers of SPs in the two regions are nm,v = pmn and nm,D = (1 − pm)n. We assume n << N, so that the mutant has a negligible effect on the population-level environment, while allowing the SPs of the mutant itself to contribute to local competition.

#### 2) Reproductive success of a sperm mass

Let rV and rD denote the expected reproductive success of a single sperm mass in the ventral and dorsal regions, respectively. We assume that this reproductive success decreases with the number of sperm competing for storage capacity in each region:

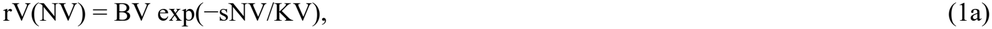

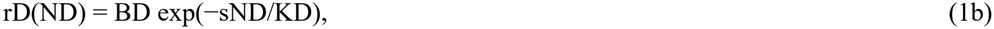

where, BV and BD represent the intrinsic reproductive value of a sperm mass in the two regions and s represents the number of spermatozoa contained in each sperm mass. Thus, BV > BD indicates an intrinsic reproductive advantage of the ventral region.

#### 3) Mutant fitness

Unlike the strict rare-mutant approximation, we allow the SPs of the mutant itself to contribute to local competition. The expected reproductive success of the mutant male is therefore

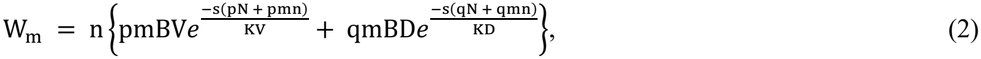

where q = 1 – p and qm = 1 – pm.

#### 4) Evolutionary stable strategy (ESS)

An evolutionarily stable strategy (ESS) is an allocation strategy p* that maximizes mutant fitness when the mutant strategy matches that of the resident population (pm = p = p*). We derived the exact first-order condition for an interior ESS and obtained an analytical approximation under the assumptions that sn/KV ≪ 1, sn/KD ≪ 1, and n ≪ N. The resulting approximate ESS is

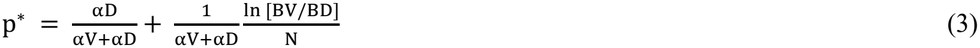

where αV = s/KV and αD = s/KD. The derivation and local stability condition for the interior ESS are provided in the Supplemental Appendix. This approximation predicts that, when BV > BD, the fraction of SPs allocated to the V region decreases with increasing resident SP number and approaches KV/(KV + KD) at high SP densities. Thus, at high densities, the predicted allocation ratio between the two regions approaches their relative effective storage capacities.

### (d) Statistical analysis

All statistical analyses were performed in RStudio (ver. 2026.11.1+204) with R (ver. 4.4.1) [44]. To test whether individual variation in SP and SR numbers correlates with females’ growth or maturity indices, we used a generalized linear model (GLM) with a negative binomial distribution and a log link (package “*stat*”). For the maturity index, we used GSI [45]. To estimate the correlation between the proportion of ventrally located SPs and total SPs in BM specimens, we fitted a GLM with a Gaussian family and a log link. The group differences in proximity of neighboring SPs, SRs and between SP and SR were analyzed using a one-way analysis of variance (ANOVA) using aov(). When the overall ANOVA was statistically significant (P < 0.05), post-hoc pairwise comparisons were conducted using Tukey’s HSD test (TukeyHSD()). Individual variation in SR and SP distributions for each segmented area was assessed using cosine similarity analysis with the R package “*lsa*”. Descriptive statistics are presented as mean ± standard deviation.

## 3 Results

Female *O. bartramii* develop a large, variable number of SR on the BM. Concomitantly, a large number of SP are transferred by males to the BM, resulting in both SR and SP becoming massively distributed and intermingled on the epithelium of the BM (figs. 1A, 1B). The more females grow (GLM: body mass, *z* = 24.84, *p* < 0.001; mantle length, *z* = 19.07, *p* < 0.001) and mature (GLM: GSI, *z* = 17.18, *p* < 0.001), the more SPs are being transferred (fig. 1C). On the contrary, the number of SR does not correlate with any metric in female status such as mantle length (GLM: p = 0.916), GSI (GLM: p = 0.9997), as well as season (GLM: p = 0.635) and remains constant (fig. 1C), suggesting a priori determination for SR with approximate number. The area of BM was segmented (fig. 1D) and thereafter the number of SP and SR was counted in each segment and their densities (number/area) were proportioned in 21 female specimens. On average, the distribution pattern in each segmented area was similar between SP and SR (fig. 1E). More precisely, the individual variation in density distribution at each segmented area was smaller in SR than in SP (mean cosine similarity: SR = 0.945, n = 21; SR = 0.818, n = 19), irrespective of the total number of SP or SR per female (figs. 1F-1I). These results suggest that SRs are primarily designated to develop in particular locations at certain numbers, and thereafter males distribute to transfer SP to those locations in accordance with SR densities. We estimated proximity (distance) between SP and SR and compared it with the distance between two neighboring SPs (SP/SP) or SRs (SR/SR). One-way ANOVA revealed a statistically significant difference between groups (F_2, 54_ = 3.17, p < 0.05). Unexpectedly, SPs were located in positions separate from SRs (figs. 2A, 2B) and exhibited significantly smaller overlapped peripheral regions compared to SP/SP or SR/SR (Tukey HSD test: p < 0.05, n = 19, fig. 2C). This suggests that the SR peripheral areas are the repellent territories that prevent SP attachment mechanistically, or males are reluctant to transfer SP to these places. Notably, the highest-density areas of SP and SR do not overlap (fig. 2A *arrows*), suggesting that the latter assumption is more likely. In addition, we found that the numbers of SP and SR within the female are almost equally distributed between the left and right sides (fig. 2D) in a highly symmetrical configuration (figs. 2E, 2F). Together, these results further support the hypothesis that males allocate sperm to the BM according to the occurrence and the pattern of SR on the BM.

**fig. 2.**
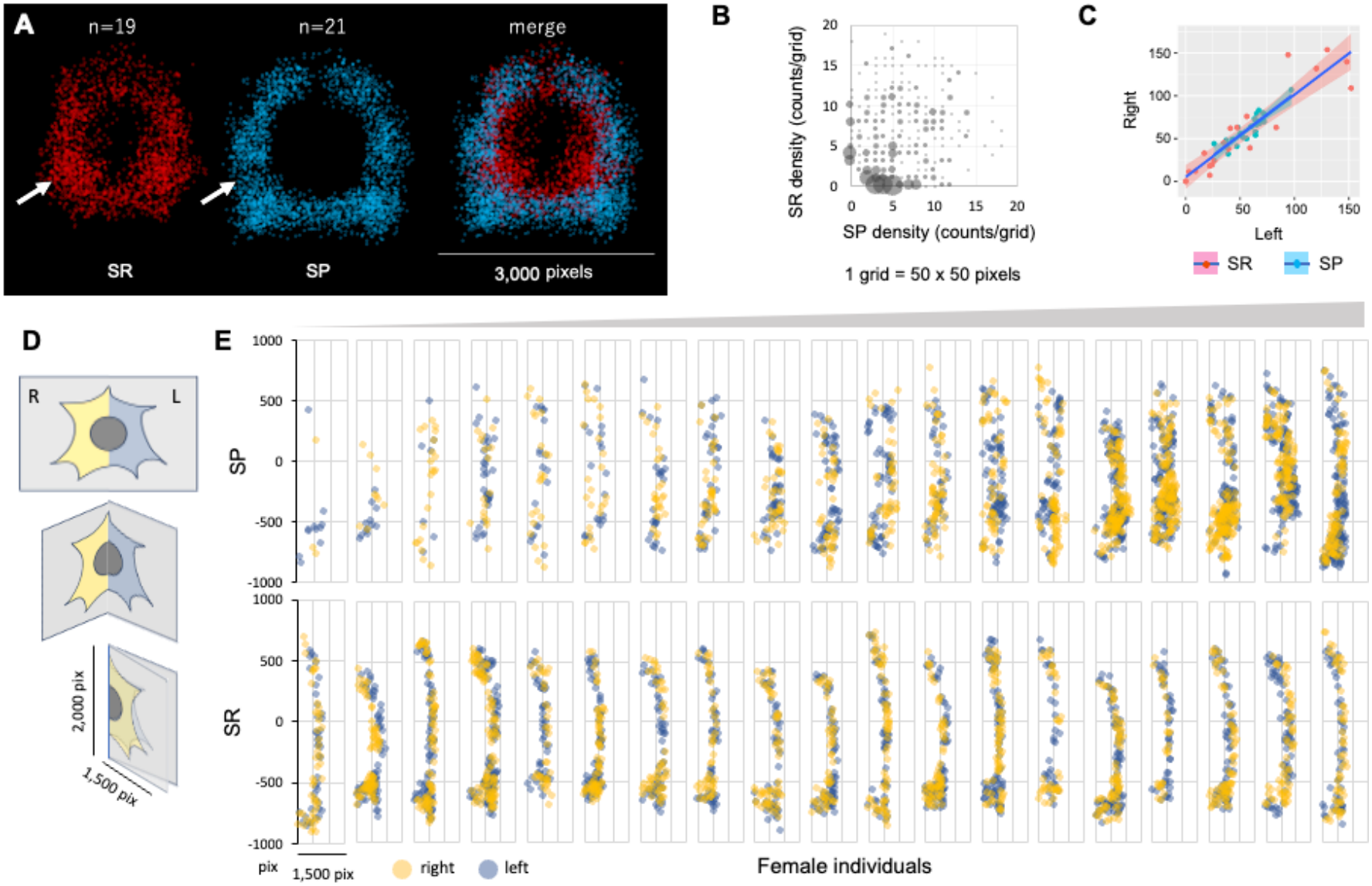
Site mapping of SP and SR on the BM. **A**, the integrated density maps of SR, SP and merged on the BM in females. **B,** the 2D plot shows a density-frequency map. The densities were calculated as the number of SP or SR per a 50 x 50 pixels grid. **C,** each point indicates the number of SP or SR on the left and right sides of BM in each female. **D,** diagrams show an overlaying method for symmetrical left-right positions. **E,** scatter plots show the superimposed images of SP (*top*) or SR (*bottom*) distribution on the x-y coordinates. The top panels are arranged from left to right in order of increasing number of SP for each individual female, with its corresponding SR panel placed underneath.

We analyzed the proportions of ventrally located SRs and SPs relative to total SRs and SPs, respectively, in female BM specimens. The results showed that while no significant correlation was observed between % ventral SR and total SR (fig. 3A), females with fewer SPs (such as < 40) had a higher % ventral SP, which decreased as the total SP number increased (GLM: n = 60, estimate ± s.e. =-0.001 ± 0.0004, *z* =-2.252, *p* = 0.0294, fig. 3B). For each BM, the bias toward the ventral side is usually greater in SP than in SR despite individual variations in the percentage of ventral SR are considerably high (fig. 3C). Furthermore, the pronounced ventral insemination bias relative to ventral SR bias, often observed in females with relatively few SPs, diminished as insemination progressed (n = 60, estimate ± s.e. =-0.001 ± 0.0004, *z* =-2.754, *p* = 0.00589, fig. 3D).

**fig. 3.**
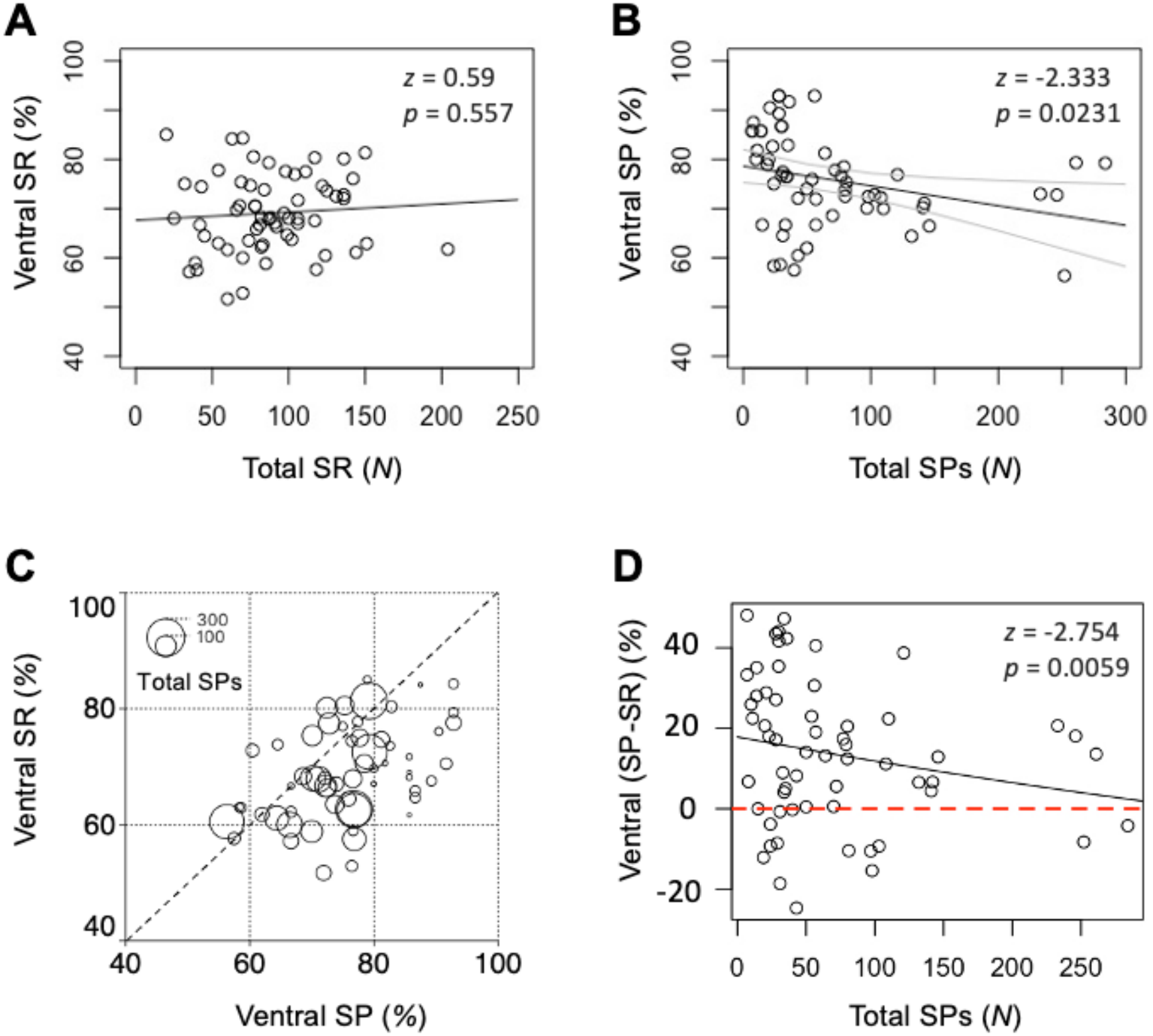
The pattern of sperm allocation shifted as insemination progressed. **A-B**, the proportions of SRs (A) and SPs (B) located on the ventral half of the BM for each female was plotted against the total numbers of SRs and SPs, respectively. In B, shown is a regression curve (*bold line*) obtained by a generalized linear model (GLM) with 95% confidence intervals (*dashed lines*). **C,** the relationship between the percentage of ventral SP and the percentage of ventral SR is shown, with the total number of SP indicated as the marker size for each female. A *broken line* indicates equal proportions between ventral SP and ventral SR. **D,** the difference in ventral proportion between SP and SR for each female was plotted as a function of total SP number. A *broken line* represents no difference (zero value).

To explore the evolutionary basis for the observed decline in the proportion of ventral SP as total SP number increases, we developed a model in which males distribute a fixed number of SPs between the ventral and dorsal regions of the female SRs (*Materials and Methods*). We fitted the model to an evolutionarily stable strategy (ESS), a strategy that cannot be invaded by a rare mutant with a different allocation strategy [46]. We assumed that ventral SPs have higher intrinsic reproductive values because sperm from these SPs are stored in the ventral SRs closer to the ovulation site, while each male’s reproductive success decreases as more males mate and local SP density increases. We set the relative storage capacities of the two regions to 7:3 to reflect the observed SR ratio (69.7 ± 8.1%, n = 41, table SI). The ESS analyses showed that the proportion of ventral SP decreases with increasing total SP number and asymptotically approaches 0.7 (fig. 4). Importantly, this qualitative pattern holds across a broad range of parameter values, provided that the ventral region has a higher intrinsic reproductive value than the dorsal region (*Materials and Methods*). Thus, proximity to the ovulation site favors disproportionate allocation to the ventral region at low SP densities, whereas increasing local competition progressively reduces this bias, ultimately leading to an allocation that converges on the relative storage capacities of the two regions.

**fig. 4.**
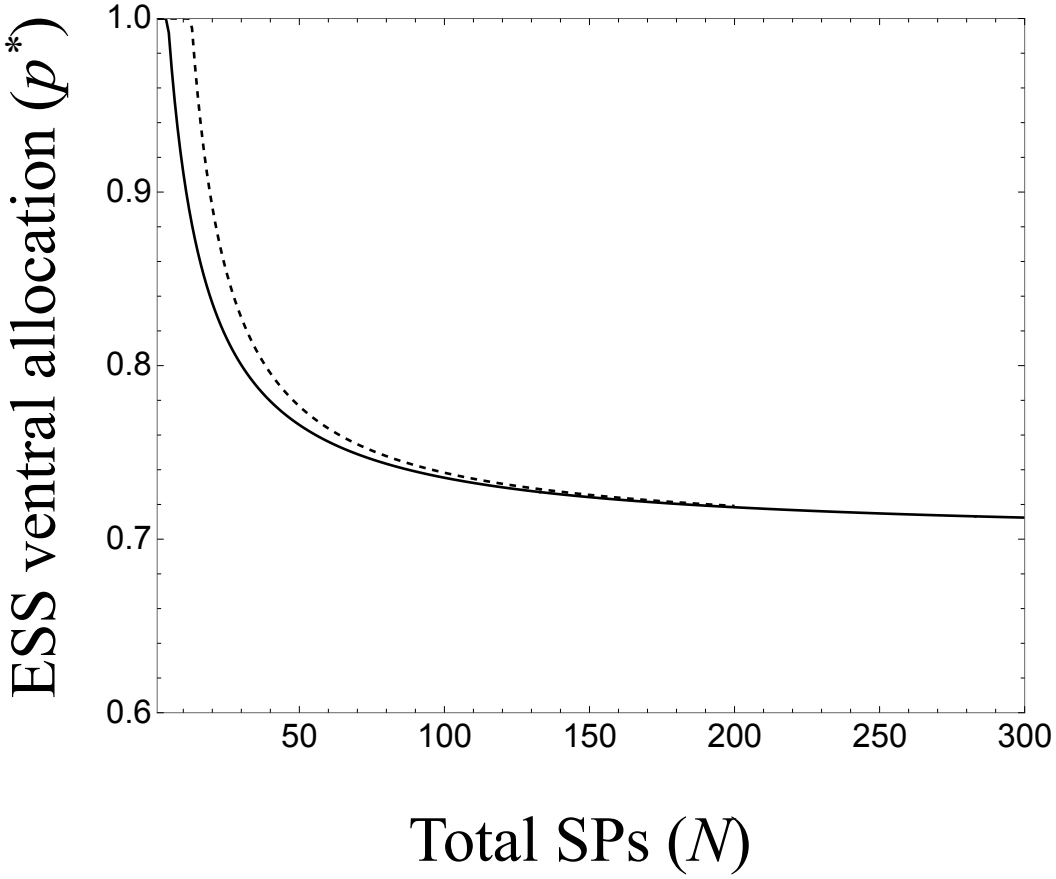
The evolutionarily stable strategy (ESS) in within-female sperm allocation. A mathematical model of evolutionarily stable allocation of SPs to the ventral region in relation to the total number of SPs. The solid curve shows the ESS calculated using the full model, which accounts for the contribution of mutant SPs to local competition. The dashed curve shows an analytical approximation that neglects the contribution of mutant SPs to local competition. Both curves show that the proportion allocated to the ventral region decreases with increasing total SP number and approaches 0.7 at high densities. The relative sperm storage capacities of the ventral and dorsal regions were set to KV = 7K and KD = 3K, respectively, with K = 3 x 10^11^, reflecting the approximate 7:3 ratio of SR (Table S1). The number of SPs per male was set to n = 4, and each SP was estimated to contain s = 3 x 10^10^ spermatozoa [70]. The intrinsic reproductive value of SPs in the ventral region was set 20% higher than that in the dorsal region (BV/BD = 6/5). The parameter values were set hypothetically to generate qualitative predictions rather than to fit empirical data.

## 4 Discussion

The theory of sperm allocation underpins cryptic male mate choice, wherein males adjust reproductive investment according to each female’s condition to optimize the distribution of limited sperm resources among females with differing reproductive potential [1, 47–49]. Consequently, males must assess each female’s current and future reproductive potential, as well as the risk of sperm competition, to determine the appropriate ejaculate quantity or quality to inseminate during each mating event. Males generally allocate more sperm to females exhibiting higher fecundity or increased promiscuity [6, 10, 19, 21, 27]. Accordingly, various mechanisms by which males detect female mating history, mating status and virginity have been identified to date (for review [50, 51]). However, relatively few studies have documented males conditionally adjusting the insemination site in response to female mating history [31, 32], presumably because this is a rare biological phenomenon across diverse taxa.

In squids and cuttlefish, males likely recognize female mating history or promiscuity through visual, olfactory or tactile cues [31–34, 52]. Males transfer SPs that adhere to the female’s external surface, where sperm remain stored for varying durations, sometimes until spawning [35]. In cuttlefish species such as *S. officinalis* [53, 54], *S. apama* [55], and *Sepia esculenta* [56], males remove existing SPs before insemination by water jetting or scraping with their arms. These behaviors are commonly referred to as ‘sperm displacement’ among internal fertilizers with high polyandrous potential [57, 58]. Generally, males performing sperm removal may not always be aware of the presence of sperm; instead, the behavior may be performed as a stereotyped routine in promiscuous species [59–62]. However, in squids such as *L. sumatrensis* and *E. chunii*, males may detect SPs attached to females and adjust insemination sites based on remnants or intact SPs from previous mates [31, 32]. We formally termed this phenomenon ‘within-female sperm allocation’ to distinguish it from the broader concept of ‘sperm allocation’ [32].

Substantial variation in insemination site choice and considerable flexibility in their usage pattern have been well documented in squids [63]. Although sperm distribution within a female may appear random in many cases, it is often non-random [42]. In principle, however, the optimal insemination site would primarily benefit males by increasing sperm access to eggs in competitive environments. Additionally, the complexity of insemination site choice is enhanced by the presence of SRs that enable long-term sperm storage.

Most species that develop SRs on the BM have no more than two SRs, typically located at the most ventral edge of the BM, likely because of the spatial proximity to the egg deposition site [41]. Consequently, males generally inseminate the ventral side. In contrast, female *O. bartramii* develop a greater number of SRs that are widely distributed on the BM, resulting in dorsal SRs positioned distally from the egg deposition site. This distribution may influence male preference for SR utilization, as fertilization success rates can vary with sperm storage location. Given these characteristics, *O. bartramii* serves as a valuable model for studying how within-female sperm allocation depends on the number of mates or SPs per female. The present study demonstrated that 1) the SP insemination pattern is closely correlated with the SR distribution pattern, 2) nevertheless, SPs and SRs do not overlap, and 3) the frequency of SP transfer is initially biased toward the ventral region and becomes increasingly proportional to the SR distribution pattern as the number of SPs increases. The mathematical model incorporated the cost of dorsal insemination by accounting for the lower fertilization success probability due to the greater distance from the egg deposition site, and the predictions were consistent with empirical data from the female cohort.

Taken together, these findings suggest that male *O. bartramii* employ two modes of insemination behavior. The first is an *a priori*, genetically determined trait that favors locations closer to the egg deposition site. The second is conditional, with males adjusting their insemination site to match the SR distribution pattern in response to the degree of female promiscuity. This study is the first to provide both a theoretical and empirical framework for within-female sperm allocation.

Several questions remain unresolved. The mathematical model incorporated a hypothetical cost for dorsal insemination; however, the actual energetic or reproductive cost of this process is currently unknown. Dorsal insemination is likely disadvantageous because the hectocotylus is positioned on the male’s ventral side, which complicates the transfer of spermatophores to female’s dorsal regions, considering the estimated “head-to-head” mating posture [39]. However, the difference in fertilization success rates of sperm residing in the SRs between ventral and dorsal regions remains undetermined. If males can perceive preexisting SPs or BM vacancies, the second question is how they can do so.

Males might use tactile sensation because cephalopod arms have long been known to express specialized sensory cells that act as contact-dependent chemosensors [64–66]. More recent work identified that octopus hectocotylus expresses CRT1 (Chemotactile Receptor for Terpenes 1) that binds to the ovarian hormone progesterone [67]. In cuttlefish species, *Sepia officinalis* [54] and *S. esculenta* [56], second-mating males remove SPs from the female BM. In the Japanese pygmy squid, *Idiosepius paradoxus*, a pair of hectocotyli is involved in SP transfer: the left hectocotylus grabs SPs, while the right hectocotylus positions itself at the female’s transfer site; then the tip of the left hectocotylus slides down along the groove of the right hectocotylus [68]. Altogether, we assume that male cephalopods may recognize the site of SP transfer. In *O. bartramii*, the highly bilateral SP patterns on the BM (figs. 2D, 2F) suggest that males of this species can also recognize BM positions specifically for insemination.

Another consideration is the opposite view of classical sperm allocation: a female sperm-storing strategy. Females may provide SRs with different reproductive values, resulting in acceptance of unselected, more heterogeneous, and greater amounts of ejaculate resources. Future analyses that quantify the extent of mixed sperm genotypes in SRs and assess spatial variation in their composition could yield deeper insights into these reproductive dynamics.

## Ethics

*O. bartramii* individuals were obtained from fisheries as dead specimens, so it was not necessary to obtain approval for animal experiments. However, we conducted our experiments following the guidelines set by the animal care committees and Guidelines for the Care and Welfare of Cephalopods in Research [69], particularly regarding the minimum number of specimens required for our experiments.

## Data accessibility

All raw data used in this study are provided as Supplementary material [71].

## Declaration of AI use

While preparing this manuscript, AI-assisted tools to improve the English language and readability of certain paragraphs. The authors then manually reviewed, validated, and edited the content as needed and took full responsibility for the final text.

## Authors’ contribution statements

YS: formal analysis, investigation and methodology; SK: investigation and methodology; KO: investigation; NS: funding acquisition; YK: conceptualization, funding acquisition and resource acquisition; AM: methodology, data curation and writing—review and editing; NH: conceptualization, funding acquisition, data curation, formal analysis, investigation, methodology and writing—original draft. All authors gave final approval for publication and agreed to be held accountable for the work performed herein.

## Acknowledgments

We thank Mr. Yoshinao Higa of the Itomon Fishery Cooperative, Okinawa, for the squids.

---

**table S1.**
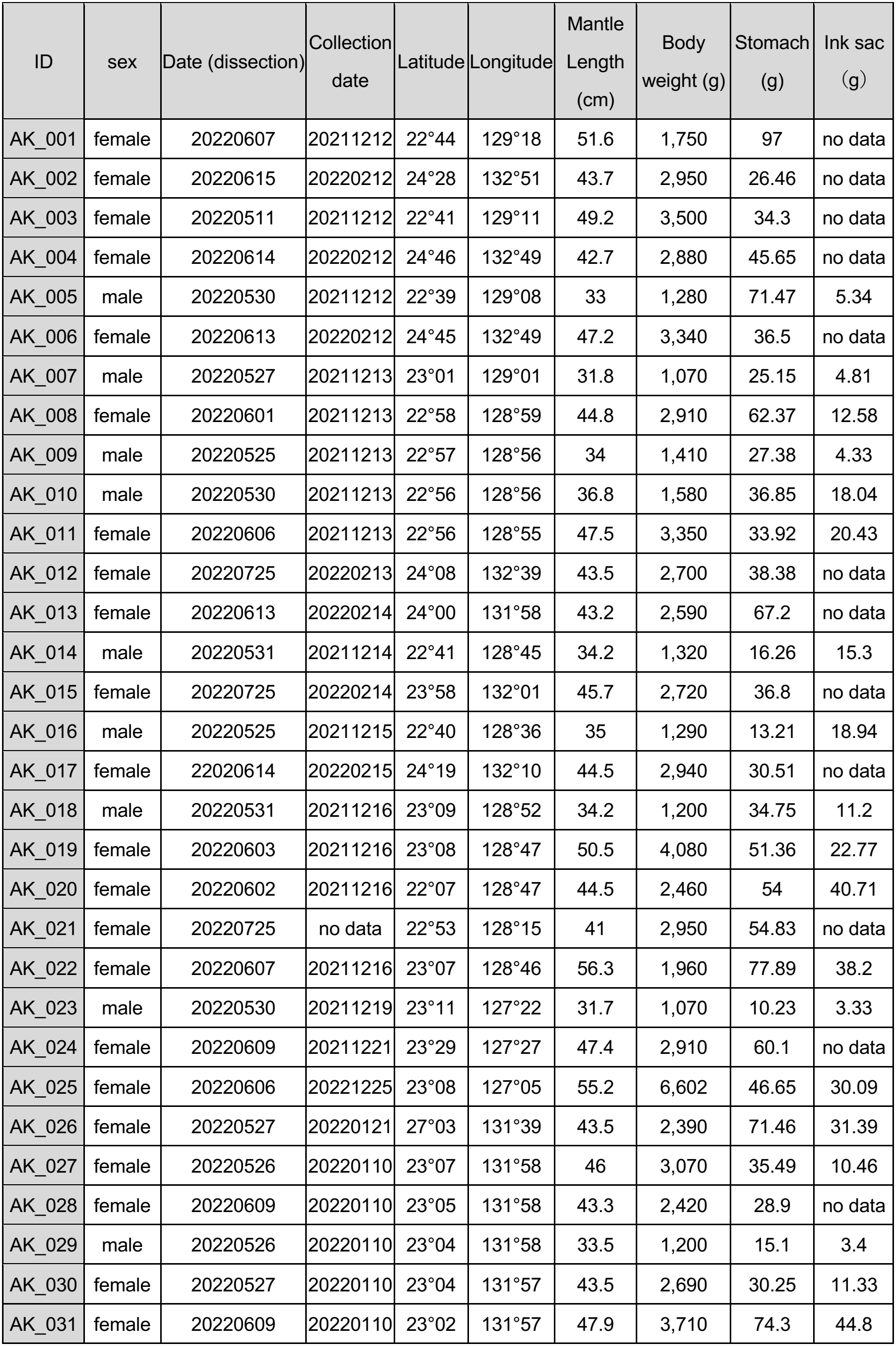
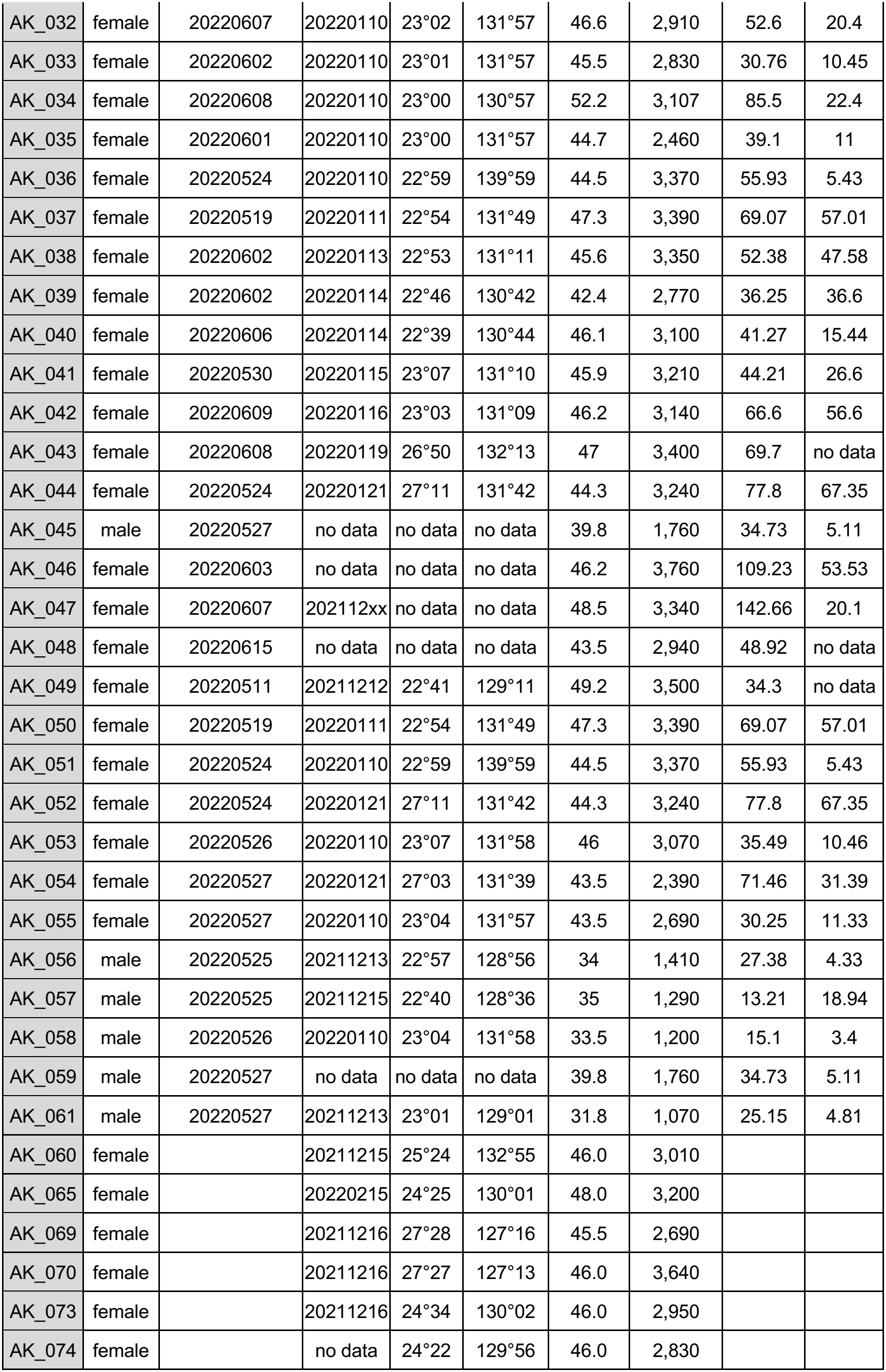
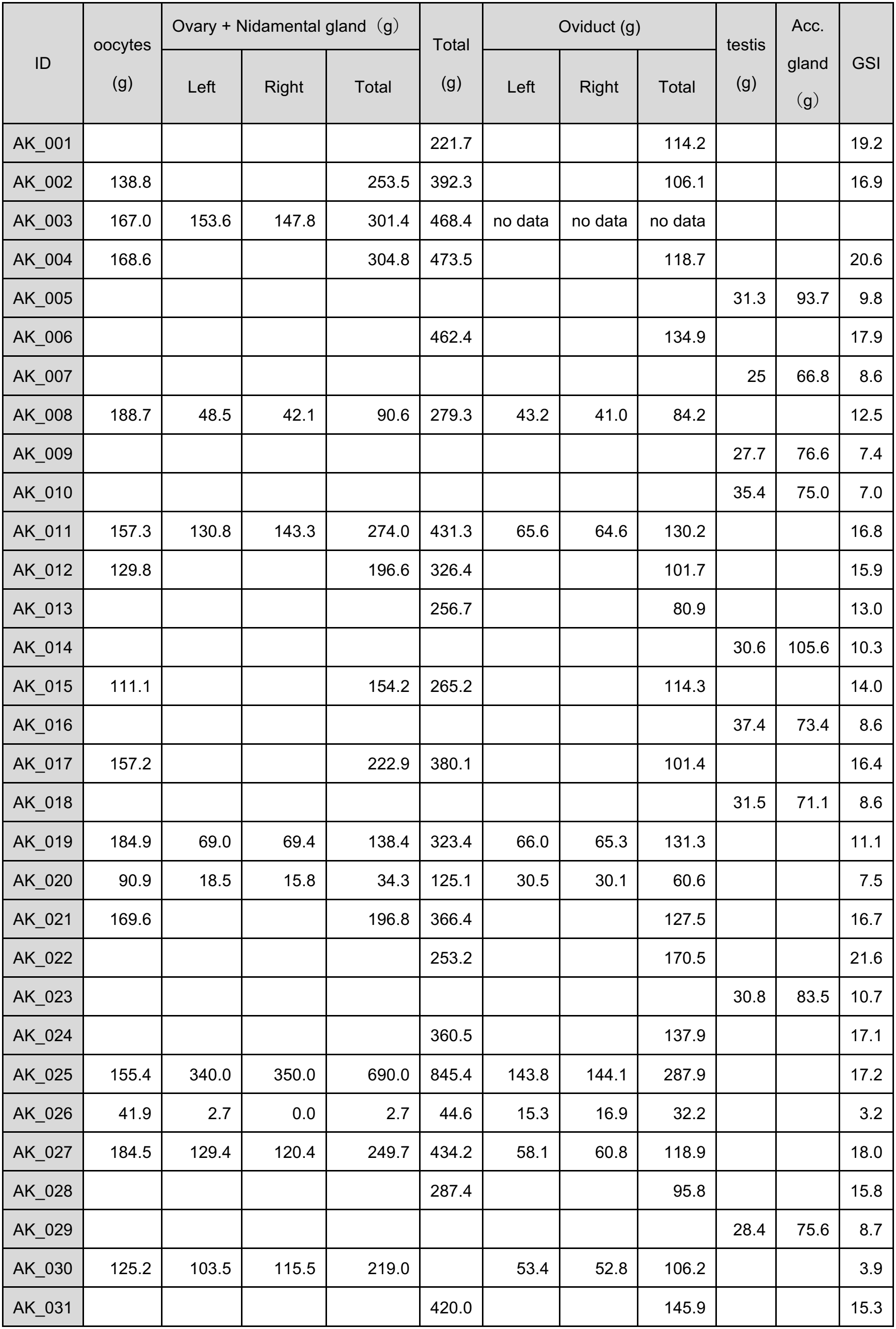
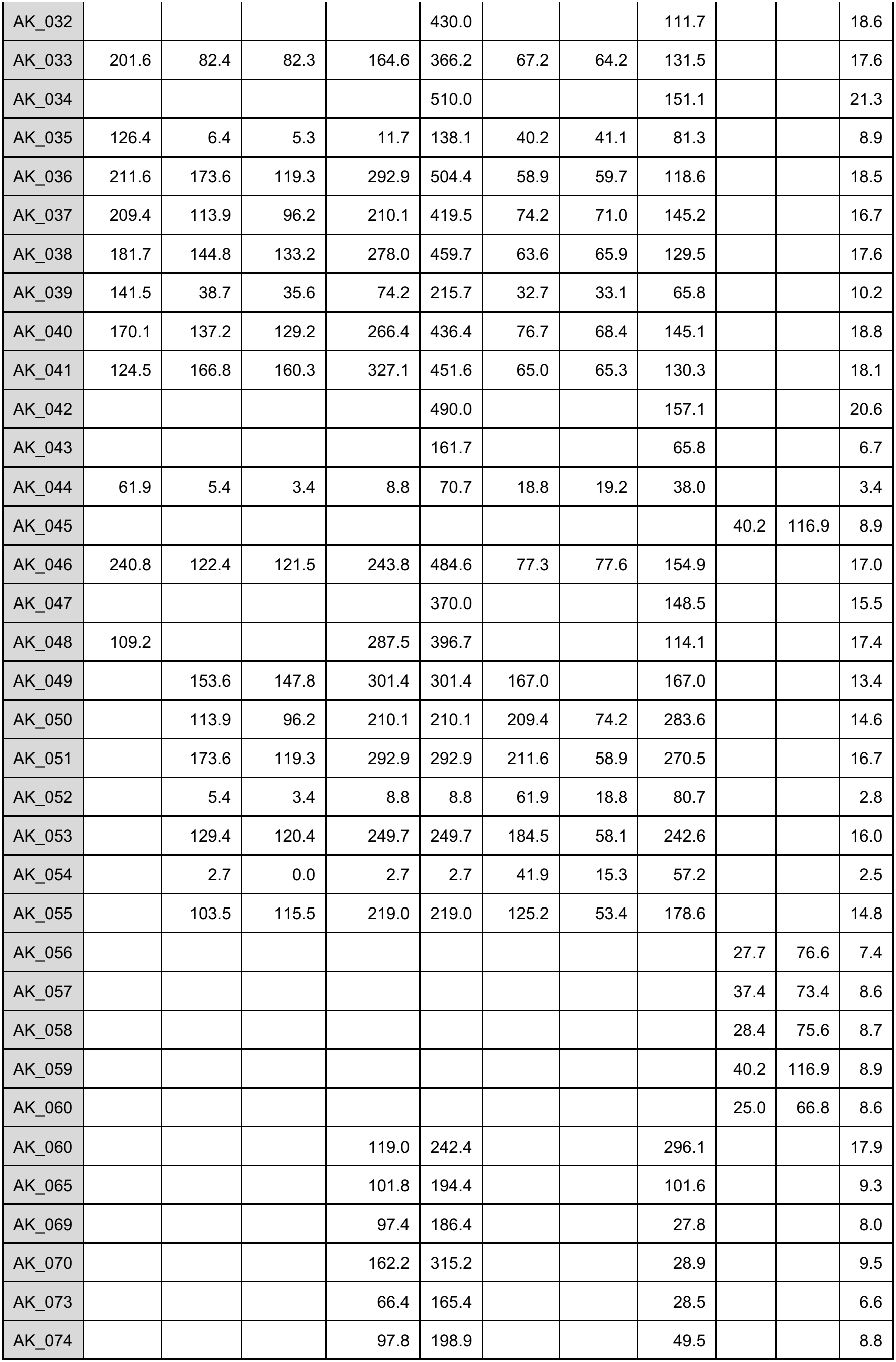
Measurements of gonadal and somatic indices of individual *O. bartramii*.

| ID | sex | Date (dissection) | Collection date | Latitude | Longitude | Mantle Length (cm) | Body weight (g) | Stomach (g) | Ink sac （g） |  |  |
|---|---|---|---|---|---|---|---|---|---|---|---|
| AK_001 | female | 20220607 | 20211212 | 22°44 | 129°18 | 51.6 | 1,750 | 97 | no data |  |  |
| AK_002 | female | 20220615 | 20220212 | 24°28 | 132°51 | 43.7 | 2,950 | 26.46 | no data |  |  |
| AK_003 | female | 20220511 | 20211212 | 22°41 | 129°11 | 49.2 | 3,500 | 34.3 | no data |  |  |
| AK_004 | female | 20220614 | 20220212 | 24°46 | 132°49 | 42.7 | 2,880 | 45.65 | no data |  |  |
| AK_005 | male | 20220530 | 20211212 | 22°39 | 129°08 | 33 | 1,280 | 71.47 | 5.34 |  |  |
| AK_006 | female | 20220613 | 20220212 | 24°45 | 132°49 | 47.2 | 3,340 | 36.5 | no data |  |  |
| AK_007 | male | 20220527 | 20211213 | 23°01 | 129°01 | 31.8 | 1,070 | 25.15 | 4.81 |  |  |
| AK_008 | female | 20220601 | 20211213 | 22°58 | 128°59 | 44.8 | 2,910 | 62.37 | 12.58 |  |  |
| AK_009 | male | 20220525 | 20211213 | 22°57 | 128°56 | 34 | 1,410 | 27.38 | 4.33 |  |  |
| AK_010 | male | 20220530 | 20211213 | 22°56 | 128°56 | 36.8 | 1,580 | 36.85 | 18.04 |  |  |
| AK_011 | female | 20220606 | 20211213 | 22°56 | 128°55 | 47.5 | 3,350 | 33.92 | 20.43 |  |  |
| AK_012 | female | 20220725 | 20220213 | 24°08 | 132°39 | 43.5 | 2,700 | 38.38 | no data |  |  |
| AK_013 | female | 20220613 | 20220214 | 24°00 | 131°58 | 43.2 | 2,590 | 67.2 | no data |  |  |
| AK_014 | male | 20220531 | 20211214 | 22°41 | 128°45 | 34.2 | 1,320 | 16.26 | 15.3 |  |  |
| AK_015 | female | 20220725 | 20220214 | 23°58 | 132°01 | 45.7 | 2,720 | 36.8 | no data |  |  |
| AK_016 | male | 20220525 | 20211215 | 22°40 | 128°36 | 35 | 1,290 | 13.21 | 18.94 |  |  |
| AK_017 | female | 22020614 | 20220215 | 24°19 | 132°10 | 44.5 | 2,940 | 30.51 | no data |  |  |
| AK_018 | male | 20220531 | 20211216 | 23°09 | 128°52 | 34.2 | 1,200 | 34.75 | 11.2 |  |  |
| AK_019 | female | 20220603 | 20211216 | 23°08 | 128°47 | 50.5 | 4,080 | 51.36 | 22.77 |  |  |
| AK_020 | female | 20220602 | 20211216 | 22°07 | 128°47 | 44.5 | 2,460 | 54 | 40.71 |  |  |
| AK_021 | female | 20220725 | no data | 22°53 | 128°15 | 41 | 2,950 | 54.83 | no data |  |  |
| AK_022 | female | 20220607 | 20211216 | 23°07 | 128°46 | 56.3 | 1,960 | 77.89 | 38.2 |  |  |
| AK_023 | male | 20220530 | 20211219 | 23°11 | 127°22 | 31.7 | 1,070 | 10.23 | 3.33 |  |  |
| AK_024 | female | 20220609 | 20211221 | 23°29 | 127°27 | 47.4 | 2,910 | 60.1 | no data |  |  |
| AK_025 | female | 20220606 | 20221225 | 23°08 | 127°05 | 55.2 | 6,602 | 46.65 | 30.09 |  |  |
| AK_026 | female | 20220527 | 20220121 | 27°03 | 131°39 | 43.5 | 2,390 | 71.46 | 31.39 |  |  |
| AK_027 | female | 20220526 | 20220110 | 23°07 | 131°58 | 46 | 3,070 | 35.49 | 10.46 |  |  |
| AK_028 | female | 20220609 | 20220110 | 23°05 | 131°58 | 43.3 | 2,420 | 28.9 | no data |  |  |
| AK_029 | male | 20220526 | 20220110 | 23°04 | 131°58 | 33.5 | 1,200 | 15.1 | 3.4 |  |  |
| AK_030 | female | 20220527 | 20220110 | 23°04 | 131°57 | 43.5 | 2,690 | 30.25 | 11.33 |  |  |
| AK_031 | female | 20220609 | 20220110 | 23°02 | 131°57 | 47.9 | 3,710 | 74.3 | 44.8 |  |  |
| AK_032 | female | 20220607 | 20220110 | 23°02 | 131°57 | 46.6 | 2,910 | 52.6 | 20.4 |  |  |
| AK_033 | female | 20220602 | 20220110 | 23°01 | 131°57 | 45.5 | 2,830 | 30.76 | 10.45 |  |  |
| AK_034 | female | 20220608 | 20220110 | 23°00 | 130°57 | 52.2 | 3,107 | 85.5 | 22.4 |  |  |
| AK_035 | female | 20220601 | 20220110 | 23°00 | 131°57 | 44.7 | 2,460 | 39.1 | 11 |  |  |
| AK_036 | female | 20220524 | 20220110 | 22°59 | 139°59 | 44.5 | 3,370 | 55.93 | 5.43 |  |  |
| AK_037 | female | 20220519 | 20220111 | 22°54 | 131°49 | 47.3 | 3,390 | 69.07 | 57.01 |  |  |
| AK_038 | female | 20220602 | 20220113 | 22°53 | 131°11 | 45.6 | 3,350 | 52.38 | 47.58 |  |  |
| AK_039 | female | 20220602 | 20220114 | 22°46 | 130°42 | 42.4 | 2,770 | 36.25 | 36.6 |  |  |
| AK_040 | female | 20220606 | 20220114 | 22°39 | 130°44 | 46.1 | 3,100 | 41.27 | 15.44 |  |  |
| AK_041 | female | 20220530 | 20220115 | 23°07 | 131°10 | 45.9 | 3,210 | 44.21 | 26.6 |  |  |
| AK_042 | female | 20220609 | 20220116 | 23°03 | 131°09 | 46.2 | 3,140 | 66.6 | 56.6 |  |  |
| AK_043 | female | 20220608 | 20220119 | 26°50 | 132°13 | 47 | 3,400 | 69.7 | no data |  |  |
| AK_044 | female | 20220524 | 20220121 | 27°11 | 131°42 | 44.3 | 3,240 | 77.8 | 67.35 |  |  |
| AK_045 | male | 20220527 | no data | no data | no data | 39.8 | 1,760 | 34.73 | 5.11 |  |  |
| AK_046 | female | 20220603 | no data | no data | no data | 46.2 | 3,760 | 109.23 | 53.53 |  |  |
| AK_047 | female | 20220607 | 202112xx | no data | no data | 48.5 | 3,340 | 142.66 | 20.1 |  |  |
| AK_048 | female | 20220615 | no data | no data | no data | 43.5 | 2,940 | 48.92 | no data |  |  |
| AK_049 | female | 20220511 | 20211212 | 22°41 | 129°11 | 49.2 | 3,500 | 34.3 | no data |  |  |
| AK_050 | female | 20220519 | 20220111 | 22°54 | 131°49 | 47.3 | 3,390 | 69.07 | 57.01 |  |  |
| AK_051 | female | 20220524 | 20220110 | 22°59 | 139°59 | 44.5 | 3,370 | 55.93 | 5.43 |  |  |
| AK_052 | female | 20220524 | 20220121 | 27°11 | 131°42 | 44.3 | 3,240 | 77.8 | 67.35 |  |  |
| AK_053 | female | 20220526 | 20220110 | 23°07 | 131°58 | 46 | 3,070 | 35.49 | 10.46 |  |  |
| AK_054 | female | 20220527 | 20220121 | 27°03 | 131°39 | 43.5 | 2,390 | 71.46 | 31.39 |  |  |
| AK_055 | female | 20220527 | 20220110 | 23°04 | 131°57 | 43.5 | 2,690 | 30.25 | 11.33 |  |  |
| AK_056 | male | 20220525 | 20211213 | 22°57 | 128°56 | 34 | 1,410 | 27.38 | 4.33 |  |  |
| AK_057 | male | 20220525 | 20211215 | 22°40 | 128°36 | 35 | 1,290 | 13.21 | 18.94 |  |  |
| AK_058 | male | 20220526 | 20220110 | 23°04 | 131°58 | 33.5 | 1,200 | 15.1 | 3.4 |  |  |
| AK_059 | male | 20220527 | no data | no data | no data | 39.8 | 1,760 | 34.73 | 5.11 |  |  |
| AK_061 | male | 20220527 | 20211213 | 23°01 | 129°01 | 31.8 | 1,070 | 25.15 | 4.81 |  |  |
| AK_060 | female |  | 20211215 | 25°24 | 132°55 | 46.0 | 3,010 |  |  |  |  |
| AK_065 | female |  | 20220215 | 24°25 | 130°01 | 48.0 | 3,200 |  |  |  |  |
| AK_069 | female |  | 20211216 | 27°28 | 127°16 | 45.5 | 2,690 |  |  |  |  |
| AK_070 | female |  | 20211216 | 27°27 | 127°13 | 46.0 | 3,640 |  |  |  |  |
| AK_073 | female |  | 20211216 | 24°34 | 130°02 | 46.0 | 2,950 |  |  |  |  |
| AK_074 | female |  | no data | 24°22 | 129°56 | 46.0 | 2,830 |  |  |  |  |
| ID | oocytes (g) | Ovary + Nidamental gland（g） |  |  | Total (g) | Oviduct (g) |  |  | testis (g) | Acc. gland （g） | GSI |
|  |  | Left | Right | Total |  | Left | Right | Total |  |  |  |
| AK_001 |  |  |  |  | 221.7 |  |  | 114.2 |  |  | 19.2 |
| AK_002 | 138.8 |  |  | 253.5 | 392.3 |  |  | 106.1 |  |  | 16.9 |
| AK_003 | 167.0 | 153.6 | 147.8 | 301.4 | 468.4 | no data | no data | no data |  |  |  |
| AK_004 | 168.6 |  |  | 304.8 | 473.5 |  |  | 118.7 |  |  | 20.6 |
| AK_005 |  |  |  |  |  |  |  |  | 31.3 | 93.7 | 9.8 |
| AK_006 |  |  |  |  | 462.4 |  |  | 134.9 |  |  | 17.9 |
| AK_007 |  |  |  |  |  |  |  |  | 25 | 66.8 | 8.6 |
| AK_008 | 188.7 | 48.5 | 42.1 | 90.6 | 279.3 | 43.2 | 41.0 | 84.2 |  |  | 12.5 |
| AK_009 |  |  |  |  |  |  |  |  | 27.7 | 76.6 | 7.4 |
| AK_010 |  |  |  |  |  |  |  |  | 35.4 | 75.0 | 7.0 |
| AK_011 | 157.3 | 130.8 | 143.3 | 274.0 | 431.3 | 65.6 | 64.6 | 130.2 |  |  | 16.8 |
| AK_012 | 129.8 |  |  | 196.6 | 326.4 |  |  | 101.7 |  |  | 15.9 |
| AK_013 |  |  |  |  | 256.7 |  |  | 80.9 |  |  | 13.0 |
| AK_014 |  |  |  |  |  |  |  |  | 30.6 | 105.6 | 10.3 |
| AK_015 | 111.1 |  |  | 154.2 | 265.2 |  |  | 114.3 |  |  | 14.0 |
| AK_016 |  |  |  |  |  |  |  |  | 37.4 | 73.4 | 8.6 |
| AK_017 | 157.2 |  |  | 222.9 | 380.1 |  |  | 101.4 |  |  | 16.4 |
| AK_018 |  |  |  |  |  |  |  |  | 31.5 | 71.1 | 8.6 |
| AK_019 | 184.9 | 69.0 | 69.4 | 138.4 | 323.4 | 66.0 | 65.3 | 131.3 |  |  | 11.1 |
| AK_020 | 90.9 | 18.5 | 15.8 | 34.3 | 125.1 | 30.5 | 30.1 | 60.6 |  |  | 7.5 |
| AK_021 | 169.6 |  |  | 196.8 | 366.4 |  |  | 127.5 |  |  | 16.7 |
| AK_022 |  |  |  |  | 253.2 |  |  | 170.5 |  |  | 21.6 |
| AK_023 |  |  |  |  |  |  |  |  | 30.8 | 83.5 | 10.7 |
| AK_024 |  |  |  |  | 360.5 |  |  | 137.9 |  |  | 17.1 |
| AK_025 | 155.4 | 340.0 | 350.0 | 690.0 | 845.4 | 143.8 | 144.1 | 287.9 |  |  | 17.2 |
| AK_026 | 41.9 | 2.7 | 0.0 | 2.7 | 44.6 | 15.3 | 16.9 | 32.2 |  |  | 3.2 |
| AK_027 | 184.5 | 129.4 | 120.4 | 249.7 | 434.2 | 58.1 | 60.8 | 118.9 |  |  | 18.0 |
| AK_028 |  |  |  |  | 287.4 |  |  | 95.8 |  |  | 15.8 |
| AK_029 |  |  |  |  |  |  |  |  | 28.4 | 75.6 | 8.7 |
| AK_030 | 125.2 | 103.5 | 115.5 | 219.0 |  | 53.4 | 52.8 | 106.2 |  |  | 3.9 |
| AK_031 |  |  |  |  | 420.0 |  |  | 145.9 |  |  | 15.3 |
| AK_032 |  |  |  |  | 430.0 |  |  | 111.7 |  |  | 18.6 |
| AK_033 | 201.6 | 82.4 | 82.3 | 164.6 | 366.2 | 67.2 | 64.2 | 131.5 |  |  | 17.6 |
| AK_034 |  |  |  |  | 510.0 |  |  | 151.1 |  |  | 21.3 |
| AK_035 | 126.4 | 6.4 | 5.3 | 11.7 | 138.1 | 40.2 | 41.1 | 81.3 |  |  | 8.9 |
| AK_036 | 211.6 | 173.6 | 119.3 | 292.9 | 504.4 | 58.9 | 59.7 | 118.6 |  |  | 18.5 |
| AK_037 | 209.4 | 113.9 | 96.2 | 210.1 | 419.5 | 74.2 | 71.0 | 145.2 |  |  | 16.7 |
| AK_038 | 181.7 | 144.8 | 133.2 | 278.0 | 459.7 | 63.6 | 65.9 | 129.5 |  |  | 17.6 |
| AK_039 | 141.5 | 38.7 | 35.6 | 74.2 | 215.7 | 32.7 | 33.1 | 65.8 |  |  | 10.2 |
| AK_040 | 170.1 | 137.2 | 129.2 | 266.4 | 436.4 | 76.7 | 68.4 | 145.1 |  |  | 18.8 |
| AK_041 | 124.5 | 166.8 | 160.3 | 327.1 | 451.6 | 65.0 | 65.3 | 130.3 |  |  | 18.1 |
| AK_042 |  |  |  |  | 490.0 |  |  | 157.1 |  |  | 20.6 |
| AK_043 |  |  |  |  | 161.7 |  |  | 65.8 |  |  | 6.7 |
| AK_044 | 61.9 | 5.4 | 3.4 | 8.8 | 70.7 | 18.8 | 19.2 | 38.0 |  |  | 3.4 |
| AK_045 |  |  |  |  |  |  |  |  | 40.2 | 116.9 | 8.9 |
| AK_046 | 240.8 | 122.4 | 121.5 | 243.8 | 484.6 | 77.3 | 77.6 | 154.9 |  |  | 17.0 |
| AK_047 |  |  |  |  | 370.0 |  |  | 148.5 |  |  | 15.5 |
| AK_048 | 109.2 |  |  | 287.5 | 396.7 |  |  | 114.1 |  |  | 17.4 |
| AK_049 |  | 153.6 | 147.8 | 301.4 | 301.4 | 167.0 |  | 167.0 |  |  | 13.4 |
| AK_050 |  | 113.9 | 96.2 | 210.1 | 210.1 | 209.4 | 74.2 | 283.6 |  |  | 14.6 |
| AK_051 |  | 173.6 | 119.3 | 292.9 | 292.9 | 211.6 | 58.9 | 270.5 |  |  | 16.7 |
| AK_052 |  | 5.4 | 3.4 | 8.8 | 8.8 | 61.9 | 18.8 | 80.7 |  |  | 2.8 |
| AK_053 |  | 129.4 | 120.4 | 249.7 | 249.7 | 184.5 | 58.1 | 242.6 |  |  | 16.0 |
| AK_054 |  | 2.7 | 0.0 | 2.7 | 2.7 | 41.9 | 15.3 | 57.2 |  |  | 2.5 |
| AK_055 |  | 103.5 | 115.5 | 219.0 | 219.0 | 125.2 | 53.4 | 178.6 |  |  | 14.8 |
| AK_056 |  |  |  |  |  |  |  |  | 27.7 | 76.6 | 7.4 |
| AK_057 |  |  |  |  |  |  |  |  | 37.4 | 73.4 | 8.6 |
| AK_058 |  |  |  |  |  |  |  |  | 28.4 | 75.6 | 8.7 |
| AK_059 |  |  |  |  |  |  |  |  | 40.2 | 116.9 | 8.9 |
| AK_060 |  |  |  |  |  |  |  |  | 25.0 | 66.8 | 8.6 |
| AK_060 |  |  |  | 119.0 | 242.4 |  |  | 296.1 |  |  | 17.9 |
| AK_065 |  |  |  | 101.8 | 194.4 |  |  | 101.6 |  |  | 9.3 |
| AK_069 |  |  |  | 97.4 | 186.4 |  |  | 27.8 |  |  | 8.0 |
| AK_070 |  |  |  | 162.2 | 315.2 |  |  | 28.9 |  |  | 9.5 |
| AK_073 |  |  |  | 66.4 | 165.4 |  |  | 28.5 |  |  | 6.6 |
| AK_074 |  |  |  | 97.8 | 198.9 |  |  | 49.5 |  |  | 8.8 |

**table S2.** Quantification of SP and SR on each side of the buccal membrane.

|  | Spermatangia (SPs) |  |  |  | Seminal receptacles (SRs) |  |  |  |
| ID | Left | Right | Dorsal | Ventral | Left | Right | Dorsal | Ventral |
|---|---|---|---|---|---|---|---|---|
| AK003 | 39 | 59 | 27 | 71 | 73 | 63 | 27 | 109 |
| AK004 | 19 | 24 | 17 | 26 | 72 | 64 | 37 | 99 |
| AK008 | 76 | 56 | 47 | 85 | 79 | 65 | 56 | 88 |
| AK011 | 33 | 17 | 19 | 31 | 107 | 97 | 78 | 126 |
| AK021 | 7 | 22 | 12 | 17 | 80 | 71 | 56 | 95 |
| AK026 | 11 | 3 | 2 | 12 | 41 | 47 | 28 | 60 |
| AK028 | 18 | 22 | 17 | 23 | 54 | 64 | 50 | 68 |
| AK030 | 63 | 47 | 33 | 77 | 48 | 37 | 35 | 50 |
| AK033 | 63 | 83 | 49 | 97 | 32 | 39 | 28 | 42 |
| AK034 | 140 | 148 | 66 | 222 | 44 | 26 | 31 | 39 |
| AK036 | 109 | 152 | 54 | 207 | 66 | 65 | 36 | 95 |
| AK040 | 148 | 94 | 56 | 186 | 51 | 53 | 39 | 65 |
| AK041 | 132 | 120 | 110 | 142 | 64 | 60 | 49 | 75 |
| AK048 | 62 | 43 | 28 | 75 | 63 | 48 | 25 | 86 |
| AK054 | 0 | 0 | 0 | 0 | 64 | 58 | 31 | 91 |
| AK060 | 37 | 43 | 22 | 58 | 49 | 43 | 31 | 61 |
| Ak065 | 24 | 26 | 13 | 37 | 56 | 50 | 35 | 71 |
| AK069 | 12 | 9 | 2 | 19 | 70 | 72 | 34 | 108 |
| AK070 | 154 | 130 | 59 | 225 | 83 | 64 | 28 | 122 |
| AK073 | 38 | 39 | 18 | 59 | 50 | 56 | 34 | 72 |
| AK074 | 0 | 0 | 0 | 0 | 68 | 68 | 38 | 98 |
| AK075 |  |  | 4 | 19 |  |  | 33 | 92 |
| AK076 |  |  | 4 | 16 |  |  | 20 | 46 |
| AK077 |  |  | 1 | 6 |  |  | 23 | 37 |
| AK078 |  |  | 3 | 33 |  |  | 23 | 55 |
| AK079 |  |  | 11 | 22 |  |  | 31 | 51 |
| AK080 |  |  | 5 | 10 |  |  | 27 | 54 |
| AK081 |  |  | 7 | 23 |  |  | 16 | 23 |
| AK082 |  |  | 10 | 14 |  |  | 20 | 34 |
| AK083 |  |  | 22 | 48 |  |  | 26 | 56 |
| AK084 |  |  | 16 | 41 |  |  | 29 | 31 |
| AK085 |  |  | 30 | 78 |  |  | 14 | 28 |
| AK086 |  |  | 13 | 41 |  |  | 16 | 29 |
| AK087 |  |  | 2 | 8 |  |  | 30 | 61 |
| AK088 |  |  | 29 | 68 |  |  | 17 | 52 |
| AK089 |  |  | 12 | 52 |  |  | 19 | 56 |
| AK090 |  |  | 2 | 26 |  |  | 11 | 59 |
| AK091 |  |  | 2 | 12 |  |  | 30 | 76 |
| AK092 |  |  | 1 | 6 |  |  | 30 | 67 |
| AK093 |  |  | 4 | 26 |  |  | 35 | 64 |
| AK094 |  |  | 4 | 26 |  |  | 27 | 52 |
| AK095 |  |  | 3 | 25 |  |  | 38 | 79 |
| AK096 |  |  | 20 | 61 |  |  | 15 | 62 |
| AK097 |  |  | 28 | 93 |  |  | 17 | 23 |
| AK098 |  |  | 17 | 62 |  |  | 23 | 55 |
| AK099 |  |  | 2 | 9 |  |  | 20 | 48 |
| AK100 |  |  | 11 | 20 |  |  | 22 | 62 |
| AK101 |  |  | 6 | 18 |  |  | 24 | 80 |
| AK102 |  |  | 4 | 15 |  |  | 3 | 17 |
| AK103 |  |  | 8 | 26 |  |  | 11 | 32 |
| AK104 |  |  | 12 | 31 |  |  | 32 | 68 |
| AK105 |  |  | 21 | 59 |  |  | 27 | 47 |
| AK106 |  |  | 1 | 7 |  |  | 10 | 53 |
| AK107 |  |  | 41 | 101 |  |  | 28 | 59 |
| AK108 |  |  | 2 | 26 |  |  | 18 | 69 |
| AK109 |  |  | 42 | 99 |  |  | 8 | 17 |
| AK110 |  |  | 8 | 26 |  |  | 33 | 37 |
| AK111 |  |  | 19 | 38 |  |  | 15 | 20 |
| AK112 |  |  | 16 | 56 |  |  | 8 | 24 |
| AK113 |  |  | 4 | 52 |  |  | 22 | 76 |
| AK114 |  |  | 7 | 24 |  |  | 12 | 42 |
| AK115 |  |  | 6 | 29 |  |  | 23 | 94 |

**Note: For AK075-AK115, only head specimens were available.**

## Supplemental appendix

### Mathematical analysis of the evolutionary model

#### 1) Derivation of the Evolutionary stable strategy (ESS) condition

In the main text, we presented an approximate analytical expression for the evolutionarily stable allocation strategy (ESS) describing how males allocate sperm masses (SPs) between the ventral (V) and dorsal (D) regions of the female sperm receptacle. Here, we provide the derivation of this expression, beginning with the exact condition for an interior ESS.

An interior ESS, p*, satisfies the condition that mutant fitness is maximized when the mutant adopts the same allocation strategy as the resident population:

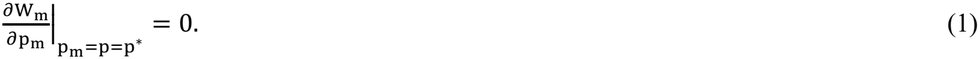

Thus,

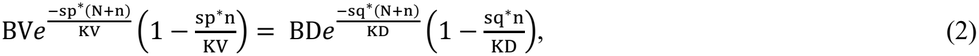

where q*= 1 – p*. This is the exact first-order condition for an interior ESS.

For an interior solution to be an evolutionarily stable strategy, the mutant fitness must be locally maximized with respect to its allocation strategy. Therefore, in addition to the first-order condition, we require the second derivative of mutant fitness with respect to pm to be negative at pm = p = p*:

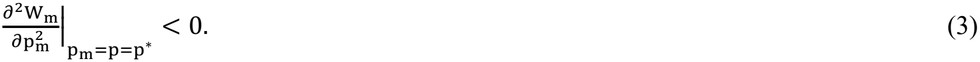

The second derivative is

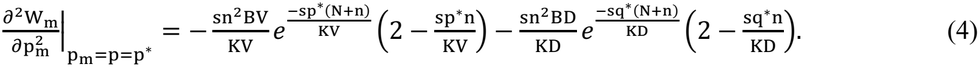

Hence, the candidate solution is locally fitness-maximizing when sp*n/KV < 2 and s(1 – p*)n/KD < 2.

Because 0 < p* < 1 and the number of SPs carried by an individual male is assumed to be smaller than the effective storage capacities, sn < KV and sn < KD, both conditions are satisfied. Hence, 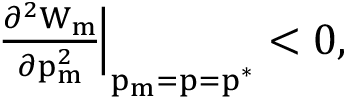 confirming that the interior solution is locally fitness-maximizing and hence a local ESS.

#### 2) Approximate analytical solution

Assuming that sn/KV << 1 and sn/KD << 1, the terms of eq. (4), sp*n/KV and s(1 – p*)n/KD are close to zero. The ESS condition then reduces to

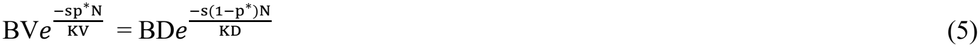

Solving this equation gives the equation (3) in the text. Thus, the simple analytical expression used below is the leading-order approximation to the exact ESS condition.

#### 3) Dependence on the total number of SPs

When BV = BD, p* = αD/(αV + αD) = KV/(KV + KD). This result indicates that, when the two sites provide equal benefits, sperm allocation is determined solely by their relative storage capacities. When BV > BD, the second term of ESS (8) is positive, and hence p* > KV/(KV + KD). Because p represents an allocation proportion, its biologically admissible range is 0 ≦ p ≦ 1. The analytical solution above is therefore an interior solution only when p* < 1. For sufficiently small resident SP numbers N, the analytical expression can exceed unity because the intrinsic reproductive advantage of the ventral region is strong relative to sperm-storage competition. In this case, the interior solution is outside the biologically admissible range, and the ESS occurs at the boundary p* = 1, corresponding to complete allocation to the ventral region.

Furthermore,

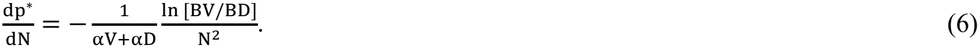

When BV > BD, dp*/dN < 0. Thus, if the intrinsic reproductive value of a sperm mass is higher in the ventral region than in the dorsal region, the evolutionarily stable fraction of SPs allocated to the ventral region decreases monotonically as the total number of resident SPs increases.

In the limit of large N,

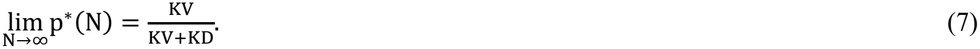

Hence,

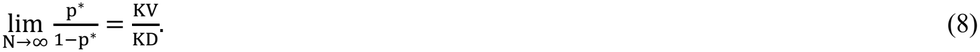

Thus, at high SP density, the ESS allocation ratio approaches the ratio of the effective SR capacities of the ventral and dorsal regions.

#### 4) Biological interpretation

The biological interpretation of the analytical result can be understood from the spatial arrangement of the female reproductive tract. SPs placed in the ventral region may have an intrinsic reproductive advantage because this region is closer to the oviduct. During egg release, sperm stored in the ventral region may therefore have a shorter distance to the site of fertilization than sperm stored in the dorsal region. This provides a biological basis for assuming that the intrinsic reproductive value of a sperm mass is higher in the ventral region than in the dorsal region (BV > BD).

When SPs are relatively scarce, this positional advantage favors a disproportionate allocation toward the ventral region. Thus, the ESS is expected to be biased toward the ventral region rather than simply matching the relative storage capacity of the two regions.

As the total number of SPs increases, however, competition for the limited SR capacity becomes increasingly important. The relative contribution of the intrinsic reproductive advantage of the ventral region becomes smaller, while the difference in storage capacity between the two regions becomes increasingly important. Consequently, the evolutionarily stable allocation progressively approaches the relative effective storage capacities of the two regions.

Interestingly, the actual numbers of female SR organs are distributed approximately in a 7:3 ratio between the ventral and dorsal regions (MV:MD ≈ 7:3). Assuming that individual SRs have comparable storage capacities, the effective storage capacities of the two regions are therefore also expected to be approximately proportional to this 7:3 ratio (KV:KD ≈ 7:3). The analytical result thus predicts that, at high SP density, the ESS approaches an allocation of approximately 70% to the ventral region (p* ≈ 0.7) and 30% to the dorsal region (1–p* ≈ 0.3).

This result provides a possible interpretation of the observed density-dependent sperm allocation pattern. At low SP density, the positional advantage of the ventral region (BV > BD) can favor an allocation exceeding 70% to the ventral region. As SP density increases, however, the relative contribution of this positional advantage diminishes, and sperm competition for limited storage capacity increasingly determines the allocation. Consequently, at high SP density, the ESS approaches the ratio of the effective storage capacities of the two regions, providing a possible explanation for the observed 7:3 allocation.

